# A global multi-institutional analysis of experimenter gender and psilocybin-induced behavior in mice

**DOI:** 10.64898/2026.12.12.773340

**Authors:** Michael Fiorillo, Natsuki Kyozawa, Jessica L. Maltman, Nerea Martínez-Álvarez, Jon Ander Santas, Tomoe Yamagami, Keisuke Yoshida, Shinji Kitagaki, Masayuki Hiramatsu, J. Javier Meana, Javier González-Maeso, Jorge E. Ortega, Daisuke Ibi, Alaina M. Jaster

**Affiliations:** Department of Pharmacology and Toxicology, Virginia Commonwealth University School of Medicine, Richmond, VA 23298, USA; Biomedical Sciences Graduate Program, Virginia Commonwealth University School of Medicine, Richmond, VA 23298, USA; Department of Chemical Pharmacology, Faculty of Pharmacy, Meijo University, Nagoya, 468-8503, Japan; Department of Pharmacology, University of the Basque Country EHU, 48940 Leioa, Bizkaia, Spain; Department of Medical Chemistry, Faculty of Pharmacy, Meijo University, Nagoya, Japan 468-8502, Japan; Biobizkaia Health Research Institute, 48903 Barakaldo, Bizkaia, Spain; Centro de Investigación Biomédica en Red de Salud Mental, Instituto de Salud Carlos III, Spain; Psychedelic Brain Science, LLC, USA

## Abstract

Classical psychedelics such as psilocybin have therapeutic potential for neuropsychiatric and substance use disorders, yet their post-acute behavioral effects in preclinical studies are less consistent than their acute hallucinogenic-like responses. We examined whether institutional setting, mouse sex, and experimenter gender were associated with variability in behavioral responses to psilocybin or its active metabolite psilocin at Virginia Commonwealth University (VCU), Meijo University, and the University of the Basque Country (EHU). Male and female C57BL/6J mice were tested by male and female experimenters at each institution. Psilocybin (VCU and EHU) or psilocin (Meijo) was administered at 1 mg/kg intraperitoneally, and forced swim test (FST) immobility was assessed 24 h later. Each FST recording was independently evaluated by male and female scorers blinded to treatment. One week later, acute head-twitch responses (HTRs) were quantified over 30 min with treatment assignments reversed. FST immobility varied substantially across institutions, with treatment reducing immobility in selected groups at VCU and Meijo but showing no detectable reduction at EHU. Experimenter gender was also associated with differences in FST immobility under specific experimental conditions. In analysis pooled across institutions, significant treatment-associated reductions were detected in male mice tested by male experimenters and female mice tested by female experimenters, but not in the other two combinations. Male and female FST scorers reached similar group-level conclusions. By contrast, treatment consistently increased HTRs across institutions, mouse sexes, and experimenter genders, although response magnitude varied. These findings reveal substantial contextual variability in post-acute FST outcomes alongside consistent acute HTR induction. Differences in compounds, animal suppliers, procedures, environmental conditions, and experimenter identity limit causal attribution to experimenter gender. Systematic reporting and experimental control of these factors may help improve the reproducibility and generalizability of psychedelic-associated behavioral findings.

## Introduction

Behavioral phenotypes in laboratory mice can be strongly influenced by environmental and methodological factors that are often incompletely reported, including housing conditions, handling procedures, testing environment, time of day, and laboratory site. Even when mouse strain, age, sex, and experimental protocols are standardized, substantial inter-laboratory variability can persist^1–3^. This issue has recently received particular attention in psychedelic research.

Classical psychedelics, including psilocybin, lysergic acid diethylamide (LSD), and *N,N*-dimethyltryptamine (DMT), have reemerged as potential therapeutic agents for a range of severe psychiatric and substance use disorders^4–9^. In particular, psilocybin, a naturally occurring psychedelic found in so-called “magic mushrooms” and a prodrug of the active metabolite psilocin, has shown rapid and sustained therapeutic effects in clinical studies of major depressive disorder and cocaine use disorder^10–12^. These findings have stimulated considerable interest in identifying the neurobiological mechanisms underlying its effects and in developing animal models that capture relevant aspects of its acute and persistent actions.

In mice, psilocybin and other classical psychedelics induce a characteristic head-twitch response (HTR), a rapid rotational movement of the head that is strongly associated with serotonin 5-HT_2A_ receptor (5-HT_2A_R) activation and is widely used as a behavioral proxy for psychedelic-like activity^13,14^. Psilocybin has also been reported to produce persistent changes in behavioral assays sensitive to antidepressant drugs, including reduced immobility in the forced swim test (FST), an assay of passive coping behavior^15–18^. However, whereas psychedelic-induced HTR is remarkably robust across studies^19^, persistent antidepressant-like behavioral effects of psilocybin have been considerably less reproducible among experimental paradigms.

Consistent with this distinction, a coordinated multi-institutional study conducted across five independent laboratories found that psilocybin produced highly reproducible acute effects, including HTR, but failed to produce reproducible persistent antidepressant-like effects 24 h after administration^20^. Despite substantial differences in absolute behavioral measurements among laboratories, normalization to within-site vehicle controls substantially reduced inter-laboratory variability for many psilocybin-induced effects. These observations emphasize that laboratory-specific factors can profoundly influence absolute behavioral measurements and may be particularly important when assessing the persistent behavioral effects of psychedelics.

One potentially important but frequently overlooked source of experimental variability is the sex and/or gender of the human experimenter^21^. Although this phenomenon has not been extensively examined in psychedelic research, previous studies have demonstrated that experimenter sex (reported as sex, not gender identity) can influence both baseline behavioral responses and the effects of psychoactive drugs. Exposure of mice and rats to male, but not female, experimenters induces a physiological stress response and stress-induced analgesia^22^. Remarkably, these effects can be reproduced by exposure to T-shirts worn by men or to male-associated olfactory stimuli, demonstrating that direct handling by the experimenter is not required. Experimenter sex has also been shown to influence behavioral and neurobiological responses to ketamine and its metabolite (2R,6R)-hydroxynorketamine, including antidepressant-like effects in the FST^23^. These effects were associated with male experimenter-induced stress and involved corticotropin-releasing factor (CRF) signaling, demonstrating that experimenter sex can determine whether a drug-induced behavioral phenotype is detected. However, there are no studies that examine gender identity and whether that identity when matched – or not – with biological sex effects drug-induced behavioral phenotypes.

These observations raise the possibility that experimenter sex and/or gender may represent an unrecognized source of variability in preclinical studies of psychedelics. Whether experimenter sex and/or gender influences psychedelic-induced behavioral responses, however, remains largely unexplored. Moreover, its effects may depend on the nature of the behavioral endpoint being measured, particularly when comparing a relatively direct readout of psychedelic-induced 5-HT_2A_R activation with a more complex, context-sensitive post-acute behavioral response.

Here, we addressed this question by examining the effects of psilocybin in male and female mice across three independent institutions in the United States, Japan, and Europe – Virginia Commonwealth University (VCU), Meijo University, and the University of the Basque Country (EHU), respectively – with experiments conducted by male and female experimenters. We compared two distinct behavioral endpoints – the acute HTR and the post-acute effect of psilocybin in the FST. This multi-institutional design allowed us to examine how drug treatment, mouse sex, experimenter gender, and institutional site interact to shape psilocybin-induced behavioral responses. Across institutions, psilocybin/psilocin produced a robust acute HTR that was largely independent of experimenter gender, whereas its post-acute effects in the FST were more sensitive to institutional and experimenter-related factors. Together, these findings identify experimenter gender as an important source of variability in selected behavioral effects of psilocybin and suggest that its influence depends on the nature of the behavioral endpoint being measured.

## Results

We examined the effects of psilocybin/psilocin on FST immobility and HTR in male and female mice at three institutions – VCU, Meijo University, and EHU. At each institution, male and female experimenters conducted behavioral testing, and male and female scorers evaluated the FST recordings. The same individuals served as experimenters and scorers within each institution, with both scorers evaluating each recording. This design allowed us to examine experimenter gender and scorer gender as separate factors (**Fig. 1A**). Following acclimation and daily handling, mice underwent FST training, received vehicle or psilocybin/psilocin 24 h later, and completed the FST test session 24 h after treatment. Subsequent HTR experiments used a drug crossover design, with head twitches quantified over 30 min (**Fig. 1B**).

**Fig. 1.**
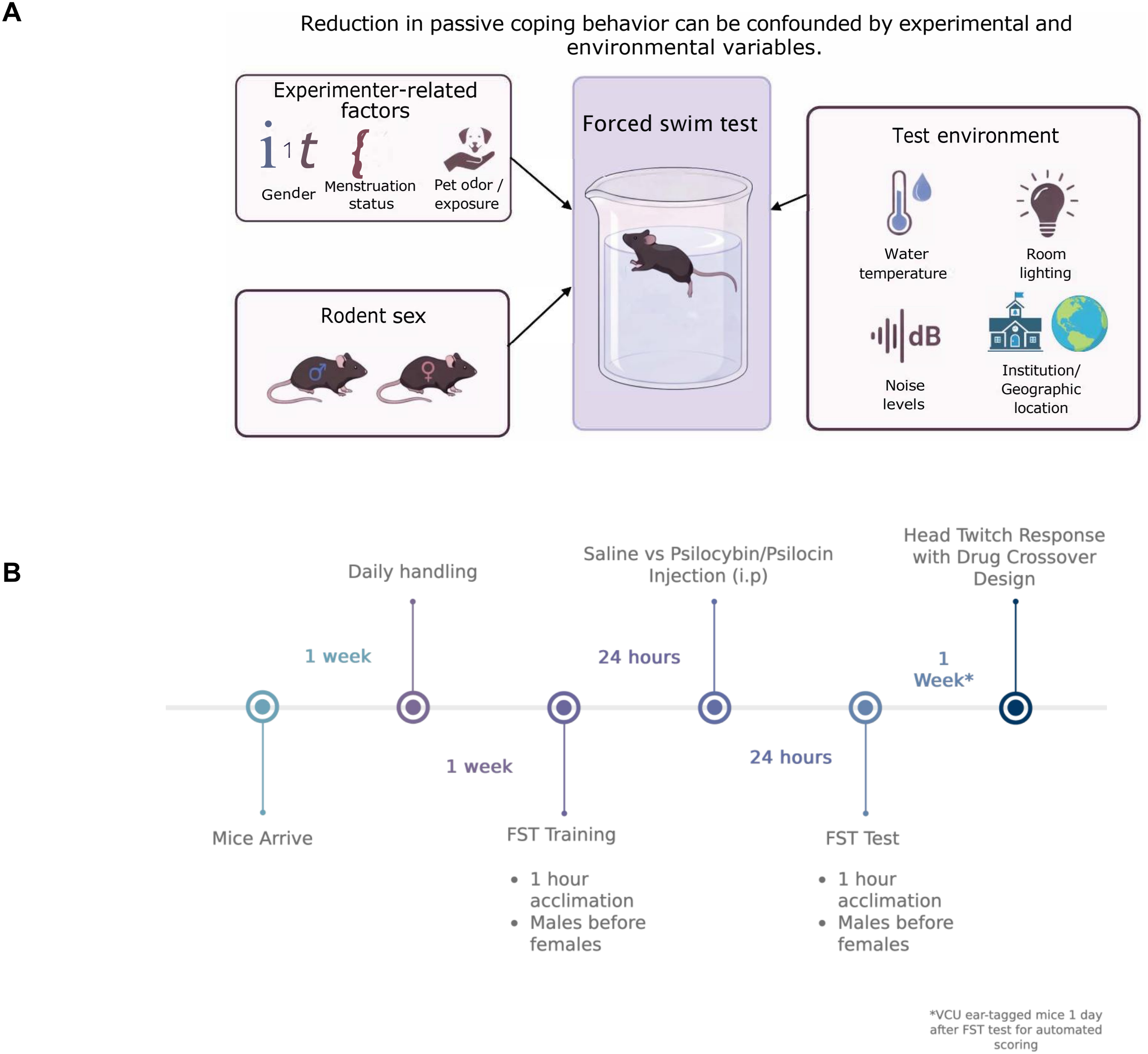
Reductions in passive coping behavior can be confounded by experimental and environmental variables. **A**) Schematic of potential sources of variability in forced swim test (FST) and head-twitch response (HTR) outcomes, including mouse sex, experimenter-related characteristics and the testing environment. (**B**) Experimental timeline. Male and female C57BL/6J mice underwent 1 week of vivarium acclimation followed by 1 week of daily handling. A 6-min habituation swim was followed 24 h later by psilocybin (VCU and EHU), psilocin (Meijo), or vehicle (saline) administration (1 mg/kg, *i.p*., for active treatments). The 6-min FST test occurred 24 h after injection, with immobility independently scored during the final 4 min by male and female scorers blinded to treatment. One week after the FST test, the same mice underwent a 30-min head-twitch response (HTR) assessment with treatment assignments reversed. At VCU, mice were ear-tagged 1 day after the FST test for magnet-based HTR detection.

Initial two-way ANOVAs examined the effects of treatment and scorer gender separately for each combination of institution, mouse sex, and experimenter gender (**Fig. S1**). At VCU, significant main effects of treatment were detected in male and female mice tested by a male experimenter (**Figs. S1A,C**). Post-hoc comparisons showed that psilocybin reduced immobility in male mice according to both scorers, whereas in female mice, a significant reduction was detected only by the female scorer (**Figs. S1A,C**). No significant treatment effects were detected in mice tested by a female experimenter at VCU (**Figs. S1B,D**). At Meijo, a significant main effect of treatment was detected in male mice tested by a female experimenter, although neither scorer-specific post-hoc comparison reached significance (**Fig. S1F**). No significant treatment effects were detected in the remaining Meijo groups (**Figs. S1E,G,H**) or at EHU (**Figs. S1I-L**). No significant main effect of scorer gender was detected in any group (**Fig. S1**). We therefore conducted three-way ANOVAs to examine institutional and experimenter-related variability while retaining scorer gender as a factor.

Comparisons across institutions revealed pronounced differences in absolute FST immobility times (**Fig. 2 and Table 3**). Across all combinations of mouse sex and experimenter gender, mice tested at Meijo generally exhibited lower immobility than those tested at VCU or EHU, with a significant main effect of institution in each analysis. Treatment effects were less consistent. In male mice tested by male experimenters, we detected a significant main effect of treatment and an institution-by-treatment interaction (**Fig. 2A and Table 3**). In male mice tested by female experimenters, neither the treatment main effect nor its interaction with institution was significant (**Fig. 2B and Table 3**). In female mice, a significant treatment main effect was detected under female experimenters (**Fig. 2D and Table 3**), but not under male experimenters (**Fig. 2C and Table 3**). These findings indicate that the post-acute effects of psilocybin/psilocin on FST immobility varied across experimental conditions.

**Fig. 2.**
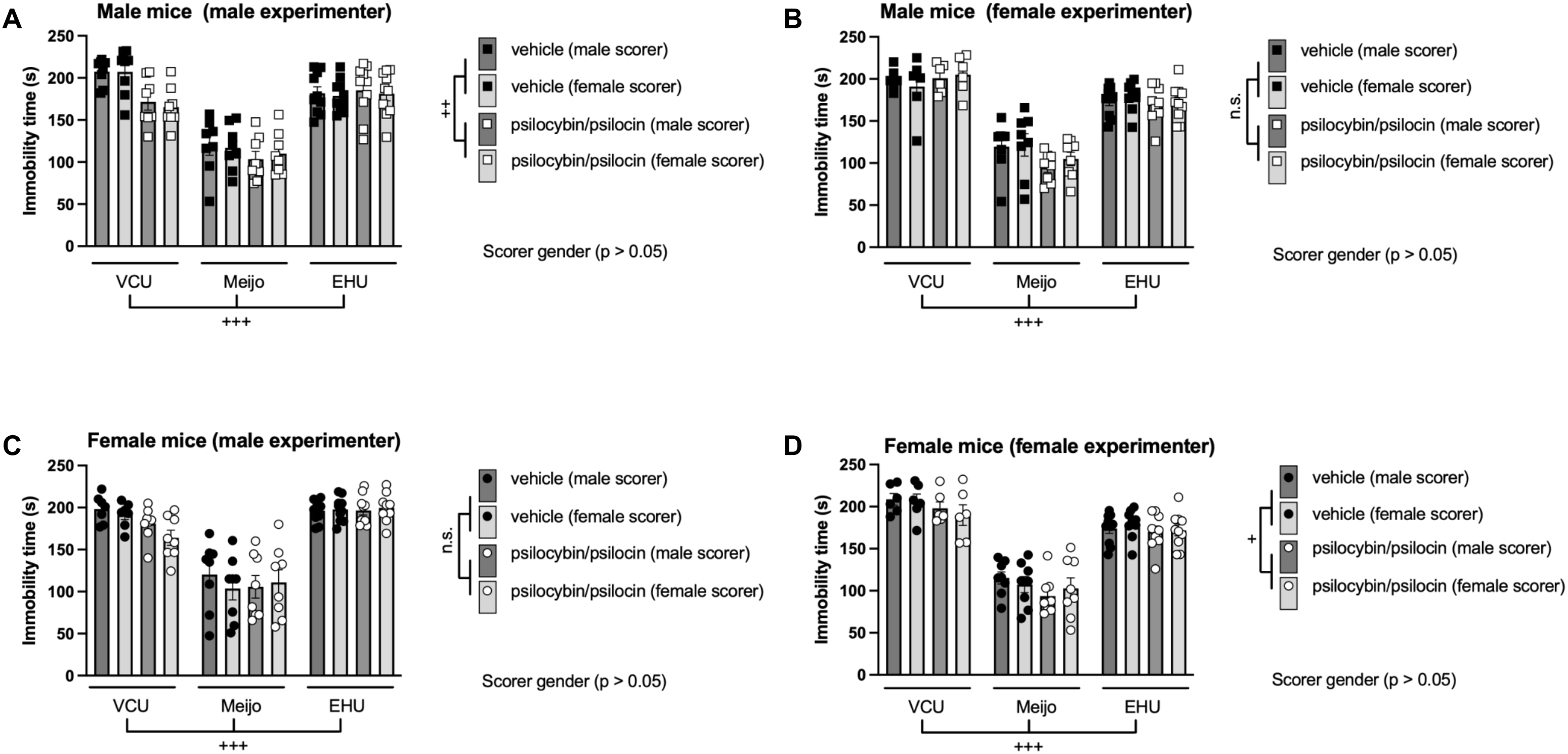
Across-institution comparisons of FST immobility stratified by mouse sex and experimenter gender. Mice received psilocybin (VCU and EHU), psilocin (Meijo), or vehicle (saline) (1 mg/kg, i.p., for active treatments), and FST immobility was quantified 24 h later. Each recording was independently evaluated by one male and one female scorer blinded to treatment. (**A,B**) Male mice tested by male (**A**) or female (**B**) experimenters. (**C,D**) Female mice tested by male (**C**) or female (**D**) experimenters (n = 6-8 mice per sex at VCU, n = 8 mice per sex at Meijo, and n = 10 mice per sex at EHU). Statistical analysis was performed using three-way ANOVA (see Table 3) (^+^p < 0.05, ^++^p < 0.01, ^+++^p < 0.001, n.s., not significant). Data show mean ± S.E.M.

**Table 1.** Drug administration and environmental conditions.

| **Parameter** | **VCU experimenter** |  | **Meijo experimenter** |  | **EHU experimenter** |  |
|  | **Male** | **Female** | **Male** | **Female** | **Male** | **Female** |
|---|---|---|---|---|---|---|
| **Psychedelic** | Psilocybin | Psilocybin | Psilocin | Psilocin | Psilocybin | Psilocybin |
| **Dates of testing** | May 18-29, 2026 | May 12-14, 2026 | Nov 5-7, 2025 | Jan 23-25, 2026 | Mar 23-25, 2026 | Mar 10-12, 2026 |
| **Time of testing** | 9:50 am-1:40 pm | 12:00-2:00 pm | 8:30 am-12:53 pm | 8:30 am-12:53 pm | 9:24 am-2:05 pm | 10:00 am-2:40 pm |
| **Holding temperature** | 21 °C | 23 °C | 22-23 °C | 22-23 °C | 22 °C | 22 °C |
| **Holding humidity** | 55% | 55% | 20-63% (*) | 20-63% (*) | 57 % | 57% |
| **Holding noise** | 59 dB | 59 dB | 65 dB | 65 dB | 63 dB | 63 dB |
| **Holding illumination** | 230 lx | 230 lx | 20-30 lx | 20-30 lx | 724 lx | 724 lx |
| **Testing temperature** | 20 °C | 20 °C | 24 °C | 24 °C | 22 °C | 22 °C |
| **Testing humidity** | 58% | 58% | 20-63% | 20-63% | 45-55% | 52% |
| **Testing noise** | 44 dB (**) | 55 dB (**) | 62 dB | 62 dB | 51 dB | 51 dB |
| **Testing illumination** | 63 lx | 50 lx | 20 lx | 20 lx | 50 lx | 50 lx |
| **Water temperature** | 23-25 °C | 23-25 °C | 24 °C | 24 °C | 23 °C | 23 °C |

(\*) An Individually Ventilated Cage (IVC) System was used
(\*\*) White noise. 61 dB.

**Table 2.** Procedures and experimenter characteristics.

| **Parameter** | **VCU experimenter** |  | **Meijo experimenter** |  | **EHU experimenter** |  |
|  | **Male** | **Female** | **Male** | **Female** | **Male** | **Female** |
|---|---|---|---|---|---|---|
| **Camera used** | iPhone 17 Pro | iPhone 12 Mini | Sony FDR-AX45A | 8K Ultra HD | Brio 4K Pro | Brio 4K Pro |
| **Menstrual cycle** | NA | Yes | NA | No | NA | No |
| **FST water changed between tests** | Yes | Yes | Yes | Yes | See below | See below |
| **Cleaning between tests** | Yes | Yes | Yes | Yes | Yes | Yes |
| **Cleaner used** | Peroxigard | Peroxigard | Ethanol 70% | Ethanol 70% | Ethanol 70% | Ethanol 70% |
| **Male mice tested before female mice** | Yes | Yes | Yes | Yes | Yes | Yes |
| **Full PPE on all days** | Yes | Yes | Yes | Yes | Yes | Yes |
| **Scents** | No | No | No | No | No | No |
| **Pets owned** | Yes | Yes | No | No | Yes | Yes |
| **Pets (type)** | 2 dogs (*) | 2 cats (*) | No | No | 1 cat (*) | 1 cat (*) |

**NA,** not applicable; **FST,** forced swim test; **PPE,** personal protective equipment.
**FST water changed between tests.** At EHU, the male experimenter changed the FST water only when switching from male to female animals. The female experimenter changed the water between rounds 3 and 4, but not after every round.
**(\*) Pets.** VCU male experimenter: 2 female dogs, one spayed and one not spayed. VCU female experimenter: 2 cats, one neutered male and one spayed female. EHU male experimenter: 1 neutered male cat. EHU female experimenter: 1 spayed female cat.

**Table 3.** Three-way ANOVA of FST immobility across institutions.

| **Source of variation** | **F[DFn, DFd]** | **P value** |
|---|---|---|
| Institution | F[2, 92] = 85.51 | P < 0.001 (<sup>+++</sup>) |
| Psilocybin/Psilocin | F[1, 92] = 9.46 | P < 0.01 (<sup>++</sup>) |
| Scorer gender | F[1, 92] = 0.10 | P > 0.05 |
| Institution × psilocybin/psilocin | F[2, 92] = 5.82 | P < 0.01 (<sup>++</sup>) |
| Institution × scorer gender | F[2, 92] = 0.12 | P > 0.05 |
| Psilocybin/Psilocin × scorer gender | F[1, 92] = 0.006 | P > 0.05 |
| Institution × psilocybin/psilocin × scorer gender | F[2, 92] = 0.18 | P > 0.05 |
| **Male mice – Female experimenter** |  |  |
| **Source of variation** | **F[DFn, DFd]** | **P value** |
| Institution | F[2, 84] = 113.3 | P < 0.001 (<sup>+++</sup>) |
| Psilocybin/Psilocin | F[1, 84] = 1.64 | P > 0.05 |
| Scorer gender | F[1, 84] = 0.24 | P > 0.05 |
| Institution × psilocybin/psilocin | F[2, 84] = 2.55 | P > 0.05 |
| Institution × scorer gender | F[2, 84] = 0.22 | P > 0.05 |
| Psilocybin/Psilocin × scorer gender | F[1, 84] = 0.35 | P > 0.05 |
| Institution × psilocybin/psilocin × scorer gender | F[2, 84] = 0.27 | P > 0.05 |
| **Female mice – Male experimenter** |  |  |
| **Source of variation** | **F[DFn, DFd]** | **P value** |
| Institution | F[2, 90] = 105.3 | P < 0.001 (<sup>+++</sup>) |
| Psilocybin/Psilocin | F[1, 90[ = 2.46 | P > 0.05 |
| Scorer gender | F[1, 90] = 0.90 | P > 0.05 |
| Institution × psilocybin/psilocin | F[2, 90] = 1.73 | P > 0.05 |
| Institution × scorer gender | F[2, 90] = 0.61 | P > 0.05 |
| Psilocybin/Psilocin × scorer gender | F[1, 90] = 0.17 | P > 0.05 |
| Institution × psilocybin/psilocin × scorer gender | F[2, 90] = 0.71 | P > 0.05 |
| **Female mice – Female experimenter** |  |  |
| **Source of variation** | **F[DFn, DFd]** | **P value** |
| Institution | F[2, 84] = 141.2 | P < 0.001 (<sup>+++</sup>) |
| Psilocybin/Psilocin | F[1, 84] = 5.11 | P < 0.05 (<sup>+</sup>) |
| Scorer gender | F[1, 84] = 0.006 | P > 0.05 |
| Institution × psilocybin/psilocin | F[2, 84] = 0.32 | P > 0.05 |
| Institution × scorer gender | F[2, 84] = 0.28 | P > 0.05 |
| Psilocybin/Psilocin × scorer gender | F[1, 84) = 0.07 | P > 0.05 |
| Institution × psilocybin/psilocin × scorer gender | F[2, 84) = 0.59 | P > 0.05 |

We next examined treatment and experimenter gender within each institution (**Fig. 3 and Table 4**). At VCU, male mice showed a significant experimenter-gender-by-treatment interaction, indicating that the effect of psilocybin differed according to experimenter gender. The main effect of experimenter gender did not reach significance (p = 0.08; **Fig. 3A and Table 4**). In female mice, psilocybin-treated groups exhibited lower immobility than vehicle-treated groups, with significant main effects of treatment and experimenter gender but no significant interaction (**Fig. 3B and Table 4**).

**Fig. 3.**
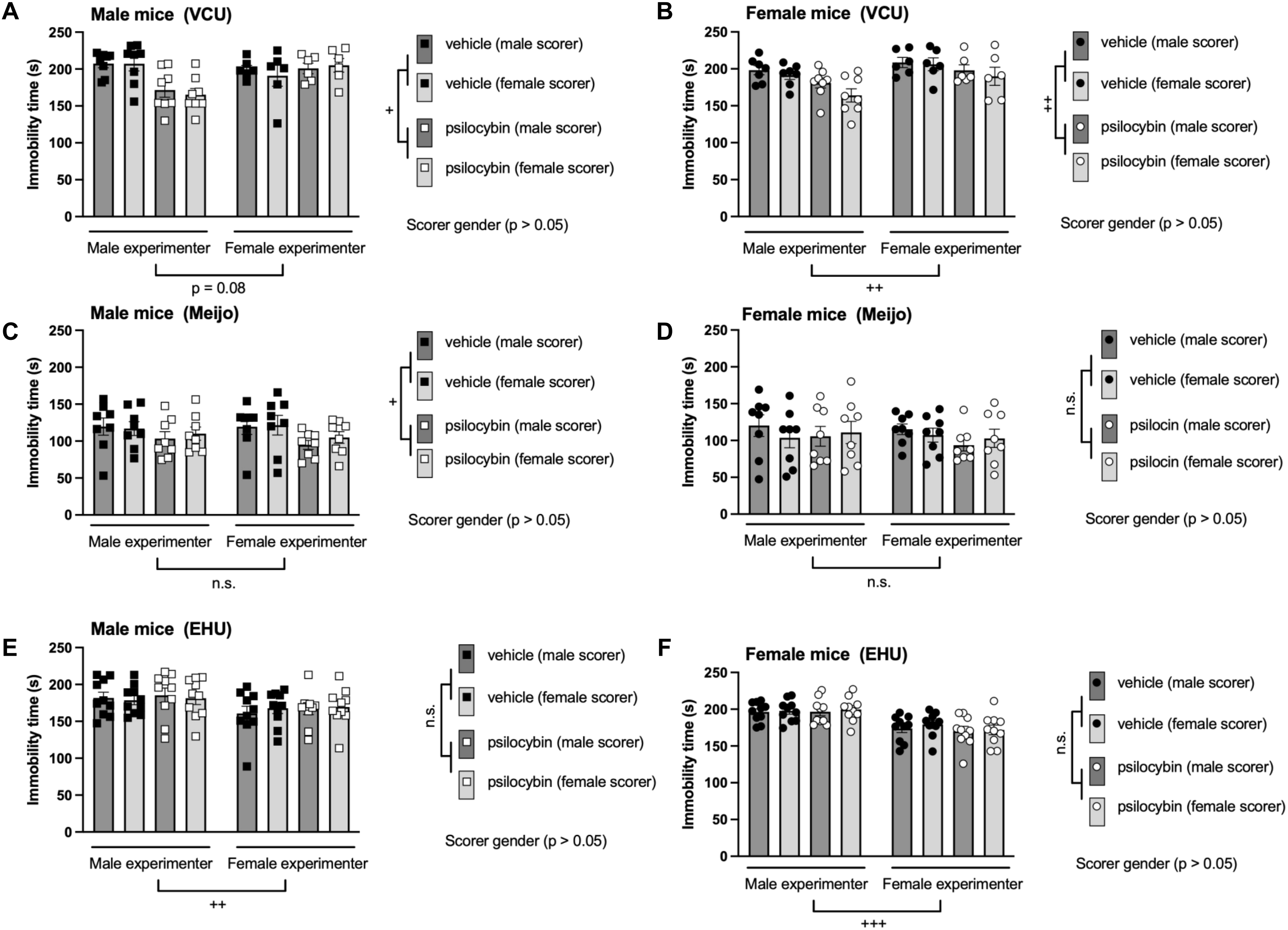
Within-institution comparisons of FST immobility by experimenter gender. Mice received psilocybin (VCU and EHU), psilocin (Meijo), or vehicle (saline) (1 mg/kg, i.p., for active treatments), and FST immobility was quantified 24 h later. Each recording was independently evaluated by one male and one female scorer blinded to treatment. (**A,B**) Male (**A**) and female (**B**) mice at VCU. (**C,D**) Male (C) and female (**D**) mice at Meijo. (**E,F**) Male (**E**) and female (**F**) mice at EHU (n = 6-8 mice per sex at VCU, n = 8 mice per sex at Meijo, and n = 10 mice per sex at EHU). Statistical analysis was performed using three-way ANOVA (see Table 4) (^+^p < 0.05, ^++^p < 0.01, ^+++^p < 0.001, n.s., not significant). Data show mean ± S.E.M.

**Table 4.** Three-way ANOVA of FST immobility within institutions.

| **VCU male mice** |  |  |
| **Source of variation** | **F[DFn, DFd]** | **P value** |
|---|---|---|
| experimenter gender | F[1, 48] = 3.09 | P = 0.085 |
| vehicle vs psilocybin | F[1, 48] = 5.86 | P < 0.05 (<sup>+</sup>) |
| scorer gender | F[1, 48] = 0.18 | P > 0.05 |
| experimenter gender × psilocybin | F[1, 48] = 12.92 | P < 0.001 (<sup>+++</sup>) |
| experimenter gender × scorer gender | F[1, 48] = 0.005 | P > 0.05 |
| psilocybin × scorer gender | F[1, 48] = 0.07 | P > 0.05 |
| experimenter gender × psilocybin × scorer gender | F[1, 48] = 0.55 | P > 0.05 |
| **VCU female mice** |  |  |
| **Source of variation** | **F[DFn, DFd]** | **P value** |
| experimenter gender | F[1, 46] = 8.89 | P < 0.01 (<sup>++</sup>) |
| vehicle vs psilocybin | F[1, 46] = 9.75 | P < 0.01 (<sup>++</sup>) |
| scorer's gender | F[1, 46] = 2.21 | P > 0.05 |
| experimenter gender × psilocybin | F[1, 46] = 0.60 | P > 0.05 |
| experimenter gender × scorer gender | F[1, 46] = 0.31 | P > 0.05 |
| psilocybin × scorer gender | F[1, 46] = 0.46 | P > 0.05 |
| experimenter's gender × psilocybin × scorer gender | F[1, 46] = 0.03 | P > 0.05 |
| **Meijo male mice** |  |  |
| **Source of variation** | **F[DFn, DFd]** | **P value** |
| experimenter gender | F[1, 56] = 0.10 | P > 0.05 |
| vehicle vs psilocin | F[1, 56] = 5.30 | P < 0.05 (<sup>+</sup>) |
| scorer gender | F[1, 56] = 0.32 | P > 0.05 |
| experimenter gender × psilocin | F[1, 56] = 0.42 | P > 0.05 |
| experimenter gender × scorer gender | F[1, 56] = 0.08 | P > 0.05 |
| psilocin × scorer gender | F[1, 56] = 0.38 | P > 0.05 |
| experimenter gender × psilocin × scorer gender | F[1, 56] = 0.002 | P > 0.05 |
| **Meijo female mice** |  |  |
| **Source of variation** | **F[DFn, DFd]** | **P value** |
| experimenter gender | F[1, 56] = 0.38 | P > 0.05 |
| vehicle vs psilocin | F[1, 56] = 0.95 | P > 0.05 |
| scorer gender | F[1, 56] = 0.09 | P > 0.05 |
| experimenter gender × psilocin | F[1, 56] = 0.29 | P > 0.05 |
| experimenter gender × scorer gender | F[1, 56] = 0.13 | P > 0.05 |
| psilocin × scorer gender | F[1, 56] = 1.29 | P > 0.05 |
| experimenter gender × psilocin × scorer gender | F[1, 56] = 0.02 | P > 0.05 |
| **EHU male mice** |  |  |
| **Source of variation** | **F[DFn, DFd]** | **P value** |
| experimenter gender | F[1, 72] = 7.26 | P < 0.01 (<sup>++</sup>) |
| vehicle vs psilocybin | F[1, 72] = 0.33 | P > 0.05 |
| scorer gender | F[1, 72] = 0.01 | P > 0.05 |
| experimenter gender × psilocybin | F[1, 72] = 0.002 | P > 0.05 |
| experimenter gender × scorer gender | F[1, 72] = 0.56 | P > 0.05 |
| psilocybin × scorer gender | F[1, 72] = 0.04 | P > 0.05 |
| experimenter gender × psilocybin × scorer gender | F[1, 72] = 0.02 | P > 0.05 |
| **EHU female mice** |  |  |
| **Source of variation** | **F[DFn, DFd]** | **P value** |
| experimenter gender | F[1, 72] = 37.88 | P < 0.001 (<sup>+++</sup>) |
| vehicle vs psilocybin | F[1, 72] = 0.36 | P > 0.05 |
| scorer gender | F[1, 72] = 0.58 | P > 0.05 |
| experimenter gender × psilocybin | F[1, 72] = 0.71 | P > 0.05 |
| experimenter gender × scorer gender | F[1, 72] = 0.02 | P > 0.05 |
| psilocybin × scorer gender | F[1, 72] = 0.01 | P > 0.05 |
| experimenter gender × psilocybin × scorer gender | F[1, 72] = 0.11 | P > 0.05 |

At Meijo, male mice showed a significant main effect of treatment, with lower immobility in psilocin-treated groups, but no significant main effect of experimenter gender or experimenter-gender-by-treatment interaction (**Fig. 3C and Table 4**). In female mice, neither main effect nor their interaction was significant (**Fig. 3D and Table 4**).

At EHU, neither male nor female mice showed a significant treatment main effect. However, both sexes showed a significant main effect of experimenter gender, with lower immobility in mice tested by female experimenters. Neither sex showed a significant experimenter-gender-by-treatment interaction (**Figs. 3E,F and Table 4**). Together, these findings indicate that experimenter gender was associated with overall FST immobility in female mice at VCU and in both sexes at EHU, whereas a significant experimenter-gender-by-treatment interaction was detected only in male mice at VCU.

Across both the between-institution and within-institution analyses, no significant main effect of scorer gender or interaction involving scorer gender was detected (**Figs. 2 and 3 and Tables 3 and 4**). Male and female scorers produced similar group-level patterns of immobility (**Fig. S2**), and analysis using the mean of their two scores for each mouse yielded comparable conclusions across institutions (**Fig. S3 and Table S1**) and within each institution (**Fig. S4 and Table S2**).

In contrast to the variable FST findings, psilocybin/psilocin increased HTR counts in male and female mice at all three institutions under both male and female experimenters, as assessed by initial two-way ANOVAs (**Fig. S5**). However, the magnitude of this response varied across institutions, with higher psilocybin-associated HTR counts at VCU than at Meijo or EHU.

Three-way ANOVAs stratified by experimenter gender revealed significant main effects of treatment and institution, as well as institution-by-treatment interactions (**Fig. 4 and Table 5**). A significant main effect of mouse sex was also detected under both male (**Fig. 4A and Table 5**) and female (**Fig. 4B and Table 5**) experimenters. Female mice generally exhibited higher psilocybin-associated HTR counts than male mice at VCU, whereas sex differences were smaller at Meijo and EHU (**Fig. 4 and Table 5**).

**Fig. 4.**
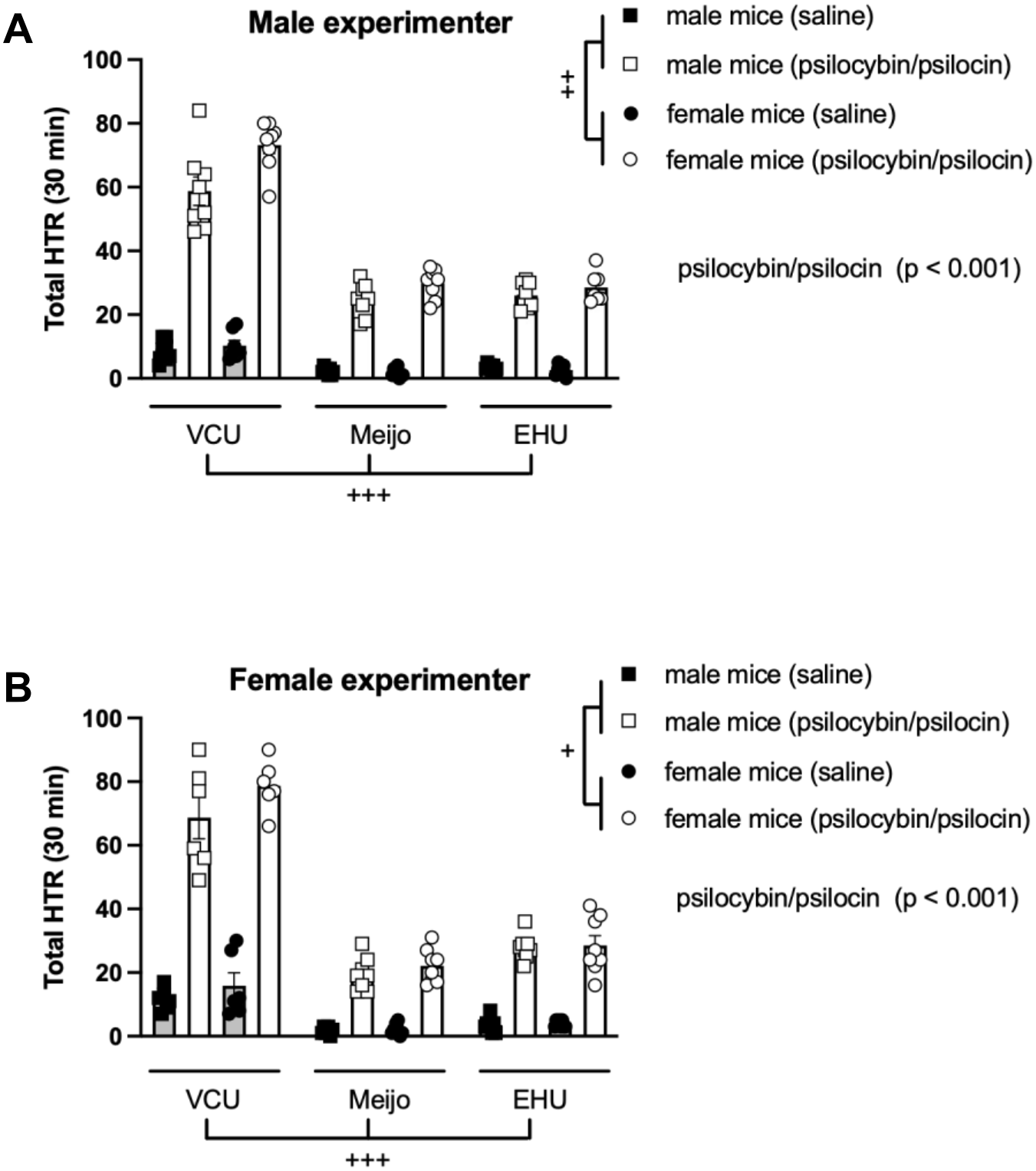
Across-institution comparisons of acute HTRs under male and female experimenters. Total HTRs were quantified for 30 min immediately after psilocybin (VCU and EHU), psilocin (Meijo), or vehicle (saline) (1 mg/kg, i.p., for active treatments). (**A,B**) Male and female mice tested by male (**A**) or female (**B**) experimenters at VCU, Meijo, and EHU (n = 6-8 mice per sex at VCU, n = 8 mice per sex at Meijo, and n = 10 mice per sex at EHU). Statistical analysis was performed using three-way ANOVA (see Table 5) (^+^p < 0.05, ^++^p < 0.01, ^+++^p < 0.001, n.s., not significant). Data show mean ± S.E.M.

**Table 5.** Three-way ANOVA of HTR across institutions.

| **Male experimenter** |  |  |
| **Source of variation** | **F[DFn, DFd]** | **P value** |
|---|---|---|
| Institution | F[2, 82] = 187.8 | P < 0.001 (<sup>+++</sup>) |
| Mouse sex | F[1, 82] = 11.14 | P < 0.01 (<sup>++</sup>) |
| Psilocybin/Psilocin | F[1, 82] = 1013 | P < 0.001 (<sup>+++</sup>) |
| Institution × mouse sex | F[2, 82] = 3.88 | P < 0.05 (<sup>+</sup>) |
| Institution × psilocybin/psilocin | F[2, 82] = 90.51 | P < 0.001 (<sup>+++</sup>) |
| Mouse sex × psilocybin/psilocin | F[1, 82] = 10.57 | P < 0.01 (<sup>++</sup>) |
| Institution × psilocybin/psilocin × mouse sex | F[2, 82] = 1.63 | P > 0.05 |
| **Female experimenter** |  |  |
| **Source of variation** | **F[DFn, DFd]** | **P value** |
| Institution | F[2, 74] = 177.0 | P < 0.001 (<sup>+++</sup>) |
| Mouse sex | F[1, 74] = 4.385 | P < 0.05 (<sup>+</sup>) |
| Psilocybin/Psilocin | F[1, 74] = 561.4 | P < 0.001 (<sup>+++</sup>) |
| Institution × mouse sex | F[2, 74] = 1.897 | P > 0.05 |
| Institution × psilocybin/psilocin | F[2, 74] = 71.64 | P < 0.001 (<sup>+++</sup>) |
| Mouse sex × psilocybin/psilocin | F[1, 74] = 0.8831 | P > 0.05 |
| Institution × psilocybin/psilocin × mouse sex | F[2, 74] = 0.2826 | P > 0.05 |

Within VCU, three-way ANOVA revealed significant main effects of treatment, mouse sex, and experimenter gender, but no significant experimenter-gender-by-treatment interaction. Overall, HTR counts were higher under female experimenters (**Fig. 5A and Table 6**).

**Fig. 5.**
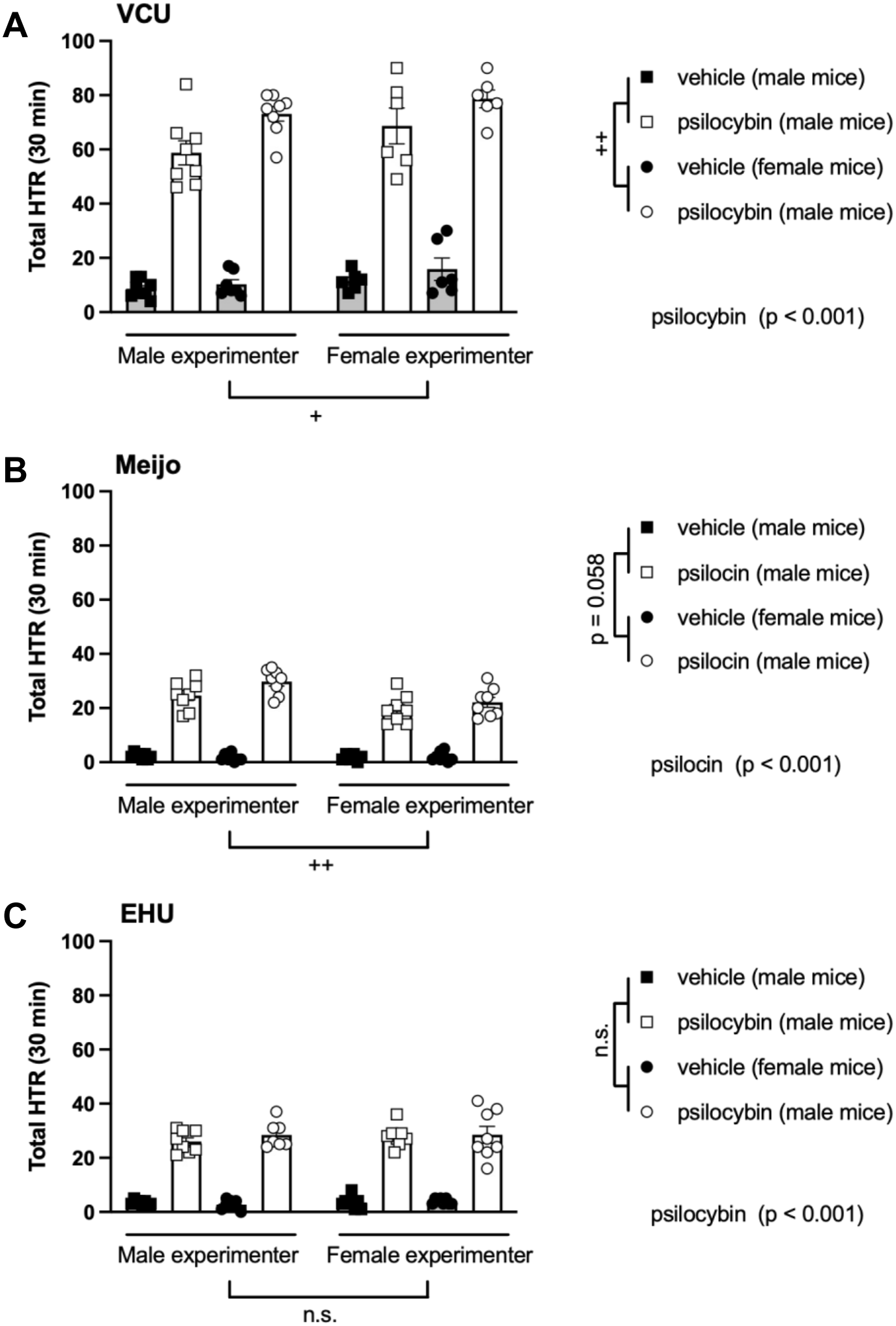
Within-institution comparisons of acute HTRs by mouse sex and experimenter gender. Total HTRs were quantified for 30 min immediately after psilocybin (VCU and EHU), psilocin (Meijo), or vehicle (saline) (1 mg/kg, i.p., for active treatments). (**A-C**) Male and female mice tested by male and female experimenters at VCU (**A**), Meijo (B), and EHU (**C**) (n = 6-8 mice per sex at VCU, n = 8 mice per sex at Meijo, and n = 10 mice per sex at EHU). Statistical analysis was performed using three-way ANOVA (see Table 6) (^+^p < 0.05, ^++^p < 0.01, ^+++^p < 0.001, n.s., not significant). Data show mean ± S.E.M.

**Table 6.** Three-way ANOVA of HTR within institutions.

| **VCU** |  |  |
| **Source of variation** | **F[DFn, DFd]** | **P value** |
|---|---|---|
| experimenter gender | F[1,47] = 5.76 | P < 0.05 (<sup>+</sup>) |
| Mouse sex | F[1, 47] = 9.32 | P < 0.01 (<sup>++</sup>) |
| Psilocybin | F[1, 47] = 548.7 | P<0.001 (<sup>+++</sup>) |
| experimenter gender × mouse sex | F[1, 47] = 0.02 | P > 0.05 |
| experimenter gender × psilocybin | F[1, 47] = 0.50 | P > 0.05 |
| Mouse sex × psilocybin | F[1, 47] = 3.41 | P=0.07 |
| experimenter gender × psilocybin × mouse sex | F[1, 47] = 0.50 | P > 0.05 |
| **Meijo Male Mice** |  |  |
| **Source of variation** | **F[DFn, DFd]** | **P value** |
| experimenter gender | F[1, 54] = 11.26 | P < 0.01 (<sup>++</sup>) |
| Mouse sex | F[1, 54] = 3.73 | P = 0.058 |
| Psilocin | F[1, 54] = 524.8 | P<0.001 (<sup>+++</sup>) |
| experimenter gender × mouse sex | F[1, 54] = 0.15 | P > 0.05 |
| experimenter gender × psilocin | F[1, 54] = 10.55 | P < 0.01 (<sup>++</sup>) |
| Mouse sex × psilocin | F[1, 54] = 4.33 | P < 0.05 (<sup>+</sup>) |
| experimenter gender × psilocin × mouse sex | F[1, 54] = 0.80 | P > 0.05 |
| **EHU Male Mice** |  |  |
| **Source of variation** | **F[DFn, DFd]** | **P value** |
| experimenter gender | F[1, 55] = 0.61 | P > 0.05 |
| Mouse sex | F[1, 55] = 0.39 | P > 0.05 |
| Psilocybin | F[1, 55] = 527.0 | P<0.001 (<sup>+++</sup>) |
| experimenter gender × mouse sex | F[1, 55] = 0.02 | P > 0.05 |
| experimenter gender × psilocybin | F[1, 55] = 0.01 | P > 0.05 |
| Mouse sex × psilocybin | F[1, 55] = 0.65 | P > 0.05 |
| experimenter gender × psilocybin × mouse sex | F[1, 55] = 0.47 | P > 0.05 |

At Meijo, psilocybin increased HTR counts under both male and female experimenters. The analysis revealed a significant main effect of experimenter gender and an experimenter-gender-by-treatment interaction, with lower psilocybin-associated HTR counts under female than male experimenters. A significant mouse-sex-by-treatment interaction was also detected (**Fig. 5B and Table 6**).

At EHU, the analysis revealed a significant main effect of treatment, but no significant main effects of experimenter gender or mouse sex, or interactions of either factor with treatment (**Fig. 5C and Table 6**).

Together, these findings demonstrate that psilocybin consistently increased HTR counts across institutions and experimenter groups, although response magnitude varied with institution, mouse sex, and, in some settings, experimenter gender.

## Discussion

This multi-institutional study indicates that the behavioral effects of psilocybin/psilocin differ in their sensitivity to institutional setting and experimenter-associated factors. Treatment consistently increased acute HTRs in male and female mice at all three institutions and under both male and female experimenters. In contrast, reductions in FST immobility 24 h after treatment were less consistent across experimental conditions. Experimenter gender was associated with overall FST immobility in several groups, whereas no significant main effects or interactions involving scorer gender were detected in the FST analyses. Together, these findings suggest that institutional and experimenter-associated factors contribute to variability in psychedelic-associated behavioral outcomes, even when independent scorers reach similar group-level conclusions.

The contrast between acute and post-acute outcomes is consistent with the coordinated multi-laboratory investigation, which identified reproducible acute effects of psilocybin/psilocin but less consistent behavioral effects 24 h after administration^20^. The present study extends that observation by examining experimenter gender alongside institutional setting and mouse sex. A consistent increase in HTR demonstrates an acute behavioral response to treatment across settings, but does not establish equivalent drug exposure or predict reduced FST immobility. Likewise, the absence of a significant FST treatment effect in some groups does not demonstrate the absence of other persistent biological effects. The reproducibility of these two endpoints should therefore be assessed separately rather than assuming that a robust acute response necessarily predicts a detectable post-acute effect.

An intriguing pattern emerged from the FST analyses pooled across institutions. Significant treatment-associated reductions in immobility were detected in matched experimenter-subject pairings, whereas treatment main effects were not significant in the other two combinations. This pattern raises the possibility that the combination of mouse sex and experimenter gender contributes to variability in post-acute behavioral responses. However, a significant treatment effect in one separately analyzed group and a nonsignificant effect in another do not establish that the treatment effects differ between groups. The apparent correspondence between mouse sex and experimenter gender should therefore be considered hypothesis-generating, pending formal testing of whether treatment effects differ across these combinations.

The within-institution analysis further qualifies this pattern by distinguishing experimenter-associated shifts in overall immobility from changes in treatment response. At EHU, both mouse sexes showed lower immobility under female experimenters, but neither the treatment main effect nor the experimenter-gender-by-treatment interaction was significant. These findings indicate a difference in overall FST behavior rather than evidence that experimenter gender modified the response to psilocybin at EHU. Female mice at VCU likewise showed main effects of treatment and experimenter gender without a significant interaction. In male mice at VCU, however, the significant interaction supports a difference in treatment response between experimenter conditions. Male mice at Meijo showed a treatment main effect without a significant experimenter-gender effect or interaction, while female mice showed neither. Thus, the across-institution pattern does not reflect a uniform relationship at every site but instead suggests unique gender-environmental interactions with possible psychosocial influence.

Previous studies suggest biological mechanisms through which experimenter-associated cues could influence these outcomes. Male-associated olfactory stimuli can induce stress responses and stress-induced analgesia in rodents^22^, and experimenter sex can modulate behavioral responses to ketamine through corticotropin-releasing factor signaling^23^. Differences in sensory exposure or stress state could therefore contribute to variability in the present study. Nevertheless, olfactory exposure, corticosterone, and CRF signaling were not measured, so these mechanisms remain untested. Furthermore, the same individuals participated in handling and experimental procedures, preventing attribution of the observed associations to a particular stage. Future studies separating experimenter exposure during handling, drug administration, and behavioral testing could determine when these contextual influences arise.

The reported institutional differences suggest variables beyond rodent sex and experimenter gender may contribute to differences in FST behavior. Some of these factors include water and room temperatures, light and noise levels, frequency of water changes and beaker cleaning, researcher’s pets, which were all recorded in detail. Many of these factors have been shown, or are hypothesized, to influence the stress associated with the FST and subsequent immobility, with potential differences in sensitivity between male and female animals^24^.

Testing-room temperatures were 20°C at VCU, 24°C at Meijo, and 22°C at EHU, while reported illumination ranged from 20 lx at Meijo to 50-63 lx at VCU and EHU. Testing schedules differed, with some sessions extending into the afternoon. Within VCU, male and female experimenter conditions also differed in reported testing noise, illumination, and holding-room temperature. White noise was used during testing at VCU, with a level of 61 dB. These variables could contribute to differences in sensory context and behavioral state, but their effects cannot be isolated because they were not independently manipulated. The lower overall immobility at Meijo may also have reduced the range available for detecting a further treatment-associated decrease, although a floor effect cannot be established without examining individual distributions.

Procedural differences in water replacement and cleaning provide further candidate explanations. VCU and Meijo reported water replacement between tests under both experimenters, while at EHU, water was reused across multiple animals. All three institutions reported cleaning between tests, using Peroxigard at VCU and 70% ethanol at Meijo and EHU. Water reuse and differences in cleaning agents could alter the sensory conditions encountered by successive animals, but the study does not establish whether these differences affected immobility. Male mice were tested before female mice at all three institutions due to reports suggesting female mice may leave behind subtle estrous odors, potentially altering male behavioral response^25,26^. However, we recognize performing the experiments in this way links mouse sex to testing order. In future studies, balancing order and recording conditions throughout each session would help distinguish sex-associated effects from changes occurring over the course of testing.

Experimenter characteristics add context to these procedural records but do not identify the relevant exposures. VCU experimenters reported ownership of dogs or cats, EHU experimenters reported cat ownership, and Meijo experimenters reported no pet. Full personal protective equipment was reported on all testing days at all three institutions, and all experimenters reported no use of scents. Pet ownership and menstrual-cycle entries are descriptive variables rather than direct measures of the sensory cues experienced by mice. Consequently, the data do not support attributing institutional or experimenter-associated differences to any of these characteristics. Their documentation instead highlights the need to measure candidate exposures directly and to avoid treating experimenter gender as independent of individual characteristics and session conditions.

Pharmacological and animal-source differences also constrain interpretation of institutional effects. Meijo administered psilocin, whereas VCU and EHU administered its prodrug psilocybin. Although both compounds were given at 1 mg/kg, equal mass doses are not equimolar and do not establish equivalent exposure to active psilocin. Differences in conversion and exposure kinetics are therefore possible contributors to both acute and post-acute outcomes. Mice were obtained from different institution-specific suppliers, adding another site-associated variable. Even within the same mouse strain, supplier-associated differences in gut microbiota may influence neuroimmune and behavioral phenotypes^27–29^. Such differences could contribute to institutional variability, although microbiota were not assessed here. Institution thus encompasses differences in drug identity, animal source, environmental conditions, and local procedures. Comparisons using a common compound and incorporating pharmacokinetic measurements would help determine the contribution of drug exposure relative to other contextual influences. However, the differences in laws in each country vary regarding controlled substances research and limits the sharing or use of the same compounds.

Although HTR increased consistently after treatment, its magnitude varied across institutions and, in some settings, with mouse sex and experimenter gender. VCU showed main effects of mouse sex and experimenter gender without a significant experimenter-gender-by-treatment interaction. Meijo showed a significant experimenter-gender-by-treatment interaction, whereas EHU showed no significant experimenter-gender effect or interaction with treatment. The acute response should therefore be described as consistently detectable across experimenter conditions rather than entirely independent of experimenter gender. HTR quantification methods also differed across institutions. VCU used magnet-based detection with additional visual inspection, while Meijo and EHU quantified video recordings.

However, previous validation demonstrated a high correlation and nearly identical absolute HTR counts between fully automated magnet-based detection and visual scoring of video recordings^30^, arguing against the detection method itself as an explanation for the higher counts at VCU. Recording devices, containers, and lighting differed as well, and direct comparison of methods under the present experimental conditions would help assess any remaining contribution of detection sensitivity. Because HTR recordings did not undergo the dual-scorer comparison used for FST, the FST scorer findings cannot be generalized to HTR quantification.

The coordinated multi-institutional design, inclusion of both mouse sexes, treatment blinding, and independent FST scoring are strengths of this study. Comparable conclusions when the two FST scores were averaged suggest that the principal patterns were robust to scorer choice, although nonsignificant scorer effects do not constitute a formal test of measurement agreement. Scores from the same mouse are paired observations, requiring their dependence to be preserved in analysis retaining both scores, which limits analysis. Generalization is also limited by the use of one male and one female experimenter per institution, which makes gender inseparable from individual identity within each site. Testing dates differed between experimenters at all three institutions, introducing possible session or cohort effects. Group sizes of 6-10 mice and multiple subgroup analyses warrant attention to effect sizes and uncertainty, particularly for nonsignificant interactions. In addition, the study examined one dose and one post-acute time point in mice without a prior experimental disease or chronic-stress manipulation, although all underwent a habituation swim. FST immobility should be interpreted within this coping assay rather than as a direct measure of depression or clinical antidepressant efficacy. HTR testing in the same animals after reversed treatment assignments also leaves prior drug and swim exposure as potential influences despite the one-week interval. Finally, while the experiments were rigorously designed to capture several detailed experimental variables and reduce confounds of specific environmental factors, there are multiple factors that remain out of the control of the experimenter. Some of these include institution-specific standards and available resources such as testing room lighting, noise, vendors of animals and controlled substances, and testing room availability which may impact timing of experiments.

These findings have direct implications for study design and reproducibility, supporting the incorporation of experimenter identity, environmental records, and procedural details into the design and reporting of preclinical psychedelic studies. Behavioral effects of psilocybin in mice should be interpreted with experimenter-subject gender matching and site-specific conditions in mind, and future protocols should standardize or explicitly report experimenter gender to avoid confounding drug effects with this variable.

Together, the findings demonstrate consistent acute HTR across diverse settings and greater contextual variability in post-acute FST outcomes, providing a framework for identifying which behavioral effects generalize across laboratories and which depend on particular experimental conditions.

## Methods

### Animals

New cohorts of male and female C57BL/6J mice were ordered at 10 weeks of age from institution-specific suppliers (VCU: Jackson Labs; Meijo: Japan SLC, Inc.; EHU: Janvier Labs). Mice were group-housed (4-5 mice per cage) under a 12-hour light/dark cycle, with food and water available ad libitum except during behavioral testing. Holding-room temperatures were 21-23 °C at VCU, 22-23 °C at Meijo, and 22 °C at EHU. Mice underwent 1 week of acclimation to the vivarium, followed by 1 week of daily handling (1 minute per mouse, without mock injections) at the same time each day (*e.g*., 1:00-2:00 p.m.). Behavioral testing was conducted at 12-14 weeks of age, with n = 6-8 (VCU), n = 8 (Meijo), and n = 10 (EHU) mice per group per sex. On testing days, mice were acclimated to the testing room for 1 hour before habituation or testing. Psilocybin was used at VCU and EHU, whereas psilocin was used at Meijo. Testing-room temperatures were 20 °C at VCU, 24 °C at Meijo, and 22 °C at EHU. Additional environmental conditions, testing procedures, and experimenter characteristics are provided in **Tables 1** and **2**.

Experiments were conducted in accordance with NIH guidelines and principles of animal care approved by the VCU Animal Care and Use Committee (#AD10001212), the Animal Ethics Board of Meijo University (permit no. 2025–2026-11), European Directive (2010/63/EU), Spanish legislation (RD 53/2013), ARRIVE guidelines and with the approval of EHU Ethical Board of Animal Welfare (reference CEEA M20/2025/264).

All efforts were made to minimize animal suffering and the number of animals used.

### Drugs

For all experiments, psilocybin (VCU: free base, Usona Institute; EHU: free base, THC Pharm) and psilocin (Meijo: free base, synthesized by Drs. K. Yoshida and S. Kitagaki as previously described^18^) were dissolved in 0.9% saline at a concentration of 0.2 mg/mL and administered at a dose of 1 mg/kg by intraperitoneal (i.p.) injection (5 μL/g body weight). Vehicle-treated mice received an equivalent volume of 0.9% saline. The 1 mg/kg dose was selected based on previous studies investigating the sustained behavioral effects of psychedelics in mice^17,18,32^, as well as dose-response experiments demonstrating maximal psilocybin-induced HTR at this dose.

### Forced Swim Test

Mice without prior experimental stress exposure were used to assess the effects of psilocybin or psilocin on FST immobility. Before testing, mice underwent daily handling as described above. On Day 1, mice underwent a 6-minute habituation swim, during which behavior was not quantified. On Day 2, approximately 24 hours after habituation, mice received psilocybin (VCU and EHU; 1 mg/kg, i.p.), psilocin (Meijo University; 1 mg/kg, i.p.), or vehicle in a room separate from the testing room. On Day 3, approximately 24 hours after treatment, mice underwent a 6-minute test swim, which was video-recorded. Two scorers, one male and one female, independently quantified immobility during the final 4 minutes of each recording. Experimenters and scorers self-reported their biological sex and gender identity, which were concordant in all cases.

Mice were placed in 2-L glass beakers (21 cm high × 12.5 cm in diameter) containing 1,600 mL of water. Water temperature was maintained at 23-25°C at VCU, 24°C at Meijo University and 23°C at EHU. Testing times and water-change procedures varied across institutions and experimenters, as detailed in **Tables 1 and 2**. Following the test swim, mice were placed on a heating pad for 1 hour.

### Head Twitch Response

One week after completion of the FST experiments, HTR testing was performed in the same cohort of mice, with treatment assignments reversed relative to the FST experiments – mice previously treated with vehicle received psilocybin/psilocin, and vice versa. On the test day, mice received psilocybin/psilocin (1 mg/kg, i.p.) or vehicle and were immediately placed in the testing container. HTRs were recorded for 30 min. The HTR consists of rapid side-to-side head movements and is used as a behavioral proxy for psychedelic-like activity in rodents ^13,19^.

At VCU, HTRs were detected as previously described^30,31^, with additional visual inspection. Briefly, mice were fitted with aluminum ear tags (Las Pias Ear Tag, Stoelting Co.) bearing neodymium magnets (N50; 3 mm diameter × 1 mm height; 50 mg). Magnets were glued to the upper surface of the tags with the south pole facing the tag. After ear-tagging, mice were returned to their home cages and allowed to acclimate to the tags for one week. Data acquisition and processing were performed as previously described^30,31^, using our signal analysis protocol in combination with a scalogram-based deep learning protocol.

At Meijo, mice were immediately placed in a testing container (44 cm length × 27 cm width × 18.7 cm height) under moderate lighting (75 lx) after psilocin or vehicle administration. Behavior was video-recorded for 30 min, and HTRs were counted under double-blind conditions as previously described, with minor modifications^18^.

At EHU, mice were immediately placed individually in an open-field arena (43 × 43 × 43 cm; 60 lx) after psilocybin or vehicle administration. Behavior was video-recorded for 30 min. The total number of HTRs during the 30-min observation period was manually quantified from the recordings by an observer blinded to the experimental conditions, as previously described^17^.

### Behavioral Scoring

At each institution, behavioral testing was conducted by male and female experimenters, who also served as scorers. Both experimenters independently scored every FST recording. Experimenters and scorers were blinded to treatment assignment. Syringes were prepared and numbered by a separate laboratory member who was not involved in behavioral testing or scoring. Male and female scorers self-reported their own gender identity.

### Environmental Controls

Environmental conditions and experimenter characteristics were documented, where available, to characterize potential sources of variability across institutions – Virginia Commonwealth University (VCU) in the United States, Meijo University in Japan, and the University of the Basque Country (Euskal Herriko Unibertsitatea, or EHU) in Europe. These included testing dates and times; temperature, humidity, noise levels, and illumination in the holding and testing rooms; FST water temperature; recording device; experimenter pet ownership; menstrual cycle information; use of personal protective equipment (PPE); and procedures for changing water and cleaning between tests. Environmental conditions are summarized in **Table 1**, and testing procedures and experimenter characteristics are summarized in **Table 2**.

### Statistical Analysis

Animals were randomly allocated into the different experimental groups. No statistical methods were used to predetermine sample sized, but our sample sizes are similar to those in our previous publications^17,18,32^. Statistical analysis was assessed using two-way or three-way ANOVA, depending upon the number of experimental conditions and independent variables. Following a significant ANOVA, specific comparisons were made using Bonferroni’s post-hoc test. All values represent mean ± S.E.M. All statistical analysis were performed with GraphPad Prism software version 11, and comparisons were considered statistically significant if p < 0.05.

## Acknowledgements

NIMH R01 MH084894 (J.G.-M.), JSPS 26K09675 (D.I.), AEI PID2021-123508OB-100 and Basque Government 1920-26 (J.E.O. and J.J.M.), and NIDA T32 DA007027 (J.L.M. and M.F.) participated in the funding of this study.

## Author contributions

A.M.J and J.G.-M. conceived the project and wrote the first draft of the manuscript. M.F. and J.L.M., supervised by J.G.-M., performed FST and HTR assays at VCU. N.K. and T.Y., supervised by M.H. and D.I., performed FST and HTR assays at Meijo University. N.M.-A. and J.A.S., supervised by J.J.M. and J.E.O, performed FST and HTR assays at EHU. K.Y. and S.K. synthesized psilocin. J.J.M., J.G.-M., J.E.O., D.I. and A.M.J. designed the experiments, supervised the research and analyzed the data. J.J.M., J.G.-M., J.E.O. and D.I. obtained funding. All authors discussed the results and commented on the manuscript before submission.

## Declaration of competing interest

J.G.-M. has consulting agreements with Boston Interactome and Neotonica, LLC.

A.M.J. owns Psychedelic Brain Science, LLC. The remaining authors declare no competing interests.

---

**Supplementary Table S1.** Three-way ANOVA of FST immobility across institutions using the mean scores of the two independent scorers.

| **Male mice** |  |  |
| **Source of variation** | **F[DFn, DFd]** | **P value** |
|---|---|---|
| Institution | F[2, 88] = 109.3 | P < 0.001 (<sup>+++</sup>) |
| Experimenter gender | F[1, 88] = 0.006 | P > 0.05 |
| Psilocybin/psilocin | F[1, 88] = 5.38 | P < 0.05 (<sup>+</sup>) |
| Institution × experimenter gender | F[2, 88] = 1.41 | P > 0.05 |
| Institution × psilocybin/psilocin | F[2, 88] = 1.16 | P > 0.05 |
| experimenter gender × psilocybin/psilocin | F[1, 88] = 1.00 | P > 0.05 |
| Institution × experimenter gender × psilocybin/psilocin | F[2, 88] = 3.46 | P < 0.05 (<sup>+</sup>) |
| **Female mice** |  |  |
| **Source of variation** | **F[DFn, DFd]** | **P value** |
| Institution | F[2, 87] = 133.2 | P < 0.001 (<sup>+++</sup>) |
| Experimenter gender | F[1, 87] = 0.72 | P > 0.05 |
| Psilocybin/psilocin | F[1, 87] = 4.06 | P < 0.05 (<sup>+</sup>) |
| Institution × experimenter gender | F[2, 87] = 6.27 | P < 0.01 (<sup>++</sup>) |
| Institution × psilocybin/psilocin | F[2, 87] = 0.90 | P > 0.05 |
| experimenter gender × psilocybin/psilocin | F[1, 87] = 0.06 | P > 0.05 |
| Institution × experimenter gender × psilocybin/psilocin | F[2, 87] = 0.32 | P > 0.05 |

**Supplementary Table S2.** Three-way ANOVA of FST immobility within institutions using the mean scores of the two independent scorers.

| **VCU** |  |  |
| **Source of variation** | **F[DFn, DFd]** | **P value** |
|---|---|---|
| Experimenter gender | F[1, 47] = 6.78 | P < 0.05 (<sup>+</sup>) |
| Mouse sex | F[1, 47] = 0.06 | P > 0.05 |
| Psilocybin | F[1, 47] = 9.43 | P < 0.01 (<sup>++</sup>) |
| Experimenter gender × mouse sex | F[1, 47] = 0.27 | P > 0.05 |
| Experimenter gender × psilocybin | F[1, 47] = 6.41 | P < 0.05 (<sup>+</sup>) |
| Mouse sex × psilocybin | F[1, 47] = 0.04 | P > 0.05 |
| Experimenter gender × mouse sex × psilocybin | F[1, 47] = 2.95 | P > 0.05 |
| **Meijo** |  |  |
| **Source of variation** | **F[DFn, DFd]** | **P value** |
| Experimenter gender | F[1, 56] = 0.24 | P > 0.05 |
| Mouse sex | F[1, 56] = 0.27 | P > 0.05 |
| Psilocin | F[1, 56] = 2.59 | P > 0.05 |
| Experimenter gender × mouse sex | F[1, 56] = 0.03 | P > 0.05 |
| Experimenter gender × psilocin | F[1, 56] = 0.36 | P > 0.05 |
| Mouse sex × psilocin | F[1, 56] = 0.26 | P > 0.05 |
| Experimenter gender × mouse sex × psilocin | F[1, 56] = 0.00004 | P > 0.05 |
| **EHU** |  |  |
| **Source of variation** | **F[DFn, DFd]** | **P value** |
| Experimenter gender | F[1, 72] = 15.18 | P < 0.001 (<sup>+++</sup>) |
| Mouse sex | F[1, 72] = 3.77 | P = 0.055 |
| Psilocybin | F[1, 72] = 0.19 | P > 0.05 |
| Experimenter gender × mouse sex | F[1, 72] = 3.77 | P = 0.055 |
| Experimenter gender × psilocybin | F[1, 72] = 0.86 | P > 0.05 |
| Mouse sex × psilocybin | F[1, 72] = 0.01 | P > 0.05 |
| Experimenter gender × mouse sex × psilocybin | F[1, 72] = 0.01 | P > 0.05 |

**Supplementary Fig S1.**
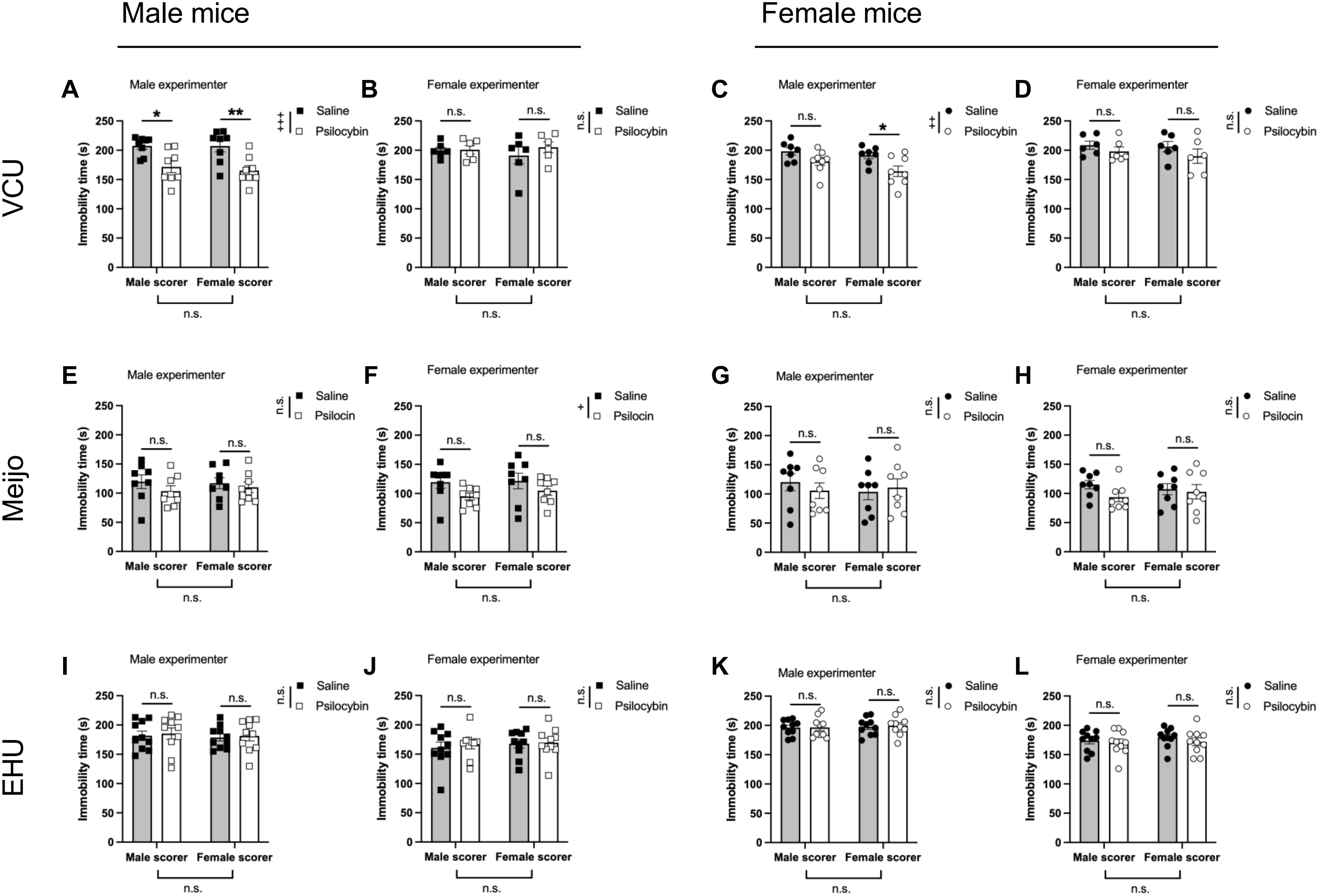
FST immobility evaluated independently by male and female scorers. Mice received psilocybin (VCU and EHU), psilocin (Meijo), or vehicle (saline) (1 mg/kg, i.p., for active treatments), and FST immobility was quantified 24 h later. Each recording was independently evaluated by one male and one female scorer blinded to treatment. (**A**) Male mice tested by male experimenter at VCU (psilocybin F[1,28] = 20.65, p < 0.001; scorer F[1,28] = 0.14, p > 0.05; interaction F[1,28] = 0.12, p > 0.05), (**B**) Male mice tested by female experimenter at VCU (psilocybin F[1,20] = 0.63, p > 0.05; scorer F[1,20] = 0.05, p > 0.05; interaction F[1,20] = 0.46, p > 0.05), (**C**) Male mice tested by female experimenter at VCU (psilocybin F[1,26] = 9.55, p < 0.01; scorer F[1,26] = 2.65, p > 0.05; interaction F[1,26] = 0.48, p > 0.05), (**D**) Female mice tested by female experimenter at VCU (psilocybin F[1,20] = 2.18, p > 0.05; scorer F[1,20] = 0.33, p > 0.05; interaction F[1,20] = 0.09, p > 0.05), (**E**) Male mice tested by male experimenter at Meijo (psilocybin F[1,28] = 1.36, p > 0.05; scorer F[1,28] = 0.84, p > 0.05; interaction F[1,28] = 0.22, p > 0.05), (**F**) Male mice tested by female experimenter at Meijo (psilocybin F[1,28] = 4.39, p < 0.05; scorer F[1,28] = 0.37, p > 0.05; interaction F[1,28] = 0.16, p > 0.05), (**G**) Female mice tested by male experimenter at Meijo (psilocybin F[1,28] = 0.06, p > 0.05; scorer F[1,28] = 0.68, p > 0.05; interaction F[1,28] = 0.59, p > 0.05), (**H**) Female mice tested by female experimenter at Meijo (psilocybin F[1,28] = 1.88, p > 0.05; scorer F[1,28] = 0.003, p > 0.05; interaction F[1,28] = 0.80, p > 0.05), (**I**) Male mice tested by male experimenter at EHU (psilocybin F[1,36] = 0.13, p > 0.05; scorer F[1,36] = 0.19, p > 0.05; interaction F[1,36] = 0.002, p > 0.05), (**J**) Male mice tested by female experimenter at EHU (psilocybin F[1,36] = 0.19, p > 0.05; scorer F[1,36] = 0.38, p > 0.05; interaction F[1,36] = 0.06, p > 0.05), (**K**) Female mice tested by male experimenter at EHU (psilocybin F[1,36] = 0.03, p > 0.05; scorer F[1,36] = 0.23, p > 0.05; interaction F[1,36] = 0.03, p > 0.05), and (**L**) Female mice tested by female experimenter at EHU (psilocybin F[1,36] = 0.35, p > 0.05; scorer F[1,36] = 0.55, p > 0.05; interaction F[1,36] = 0.09, p > 0.05). Statistical analysis was performed using two-way ANOVA (^+^p < 0.05, ^++^p < 0.01, ^+++^p < 0.001, n.s., not significant) followed by Bonferroni’s multiple comparison test (*p < 0.05, **p < 0.01, ***p < 0.001, n.s., not significant). Data show mean ± S.E.M.

**Supplementary Fig S2.**
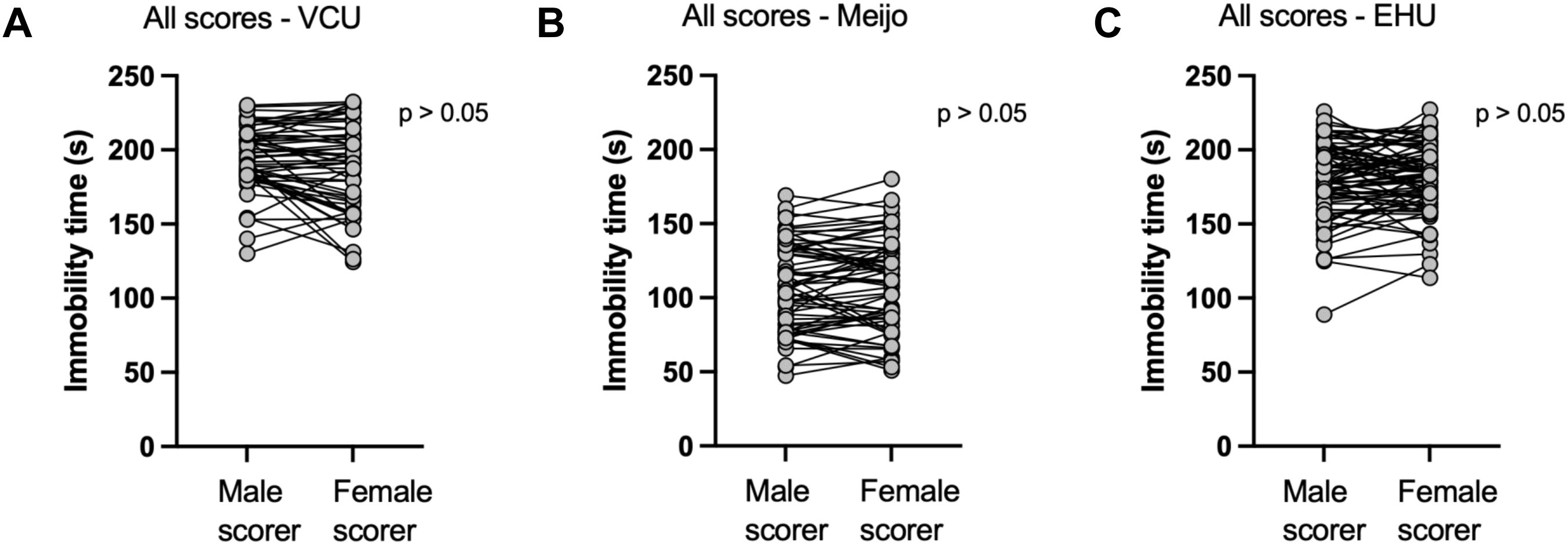
Paired FST immobility scores from male and female scorers. FST immobility scores assigned to the same recordings by male and female scorers at VCU (**A**), Meijo (**B**), and EHU (**C**). Scores were pooled across treatment groups, mouse sexes, and experimenter conditions within each institution (n = 55 mice at VCU, n = 64 mice at Meijo, and n = 80 mice at EHU). Each symbol represents one mouse’s immobility score FST test; connecting lines link the two scores for the same mouse. Statistical analysis was performed using unpaired Student’s t-test (VCU t_108_ = 1.20, p > 0.05; Mejio t_126_ = 0.15, p > 0.05; EHU t_158_ = 0.48, p > 0.05).

**Supplementary Fig S3.**
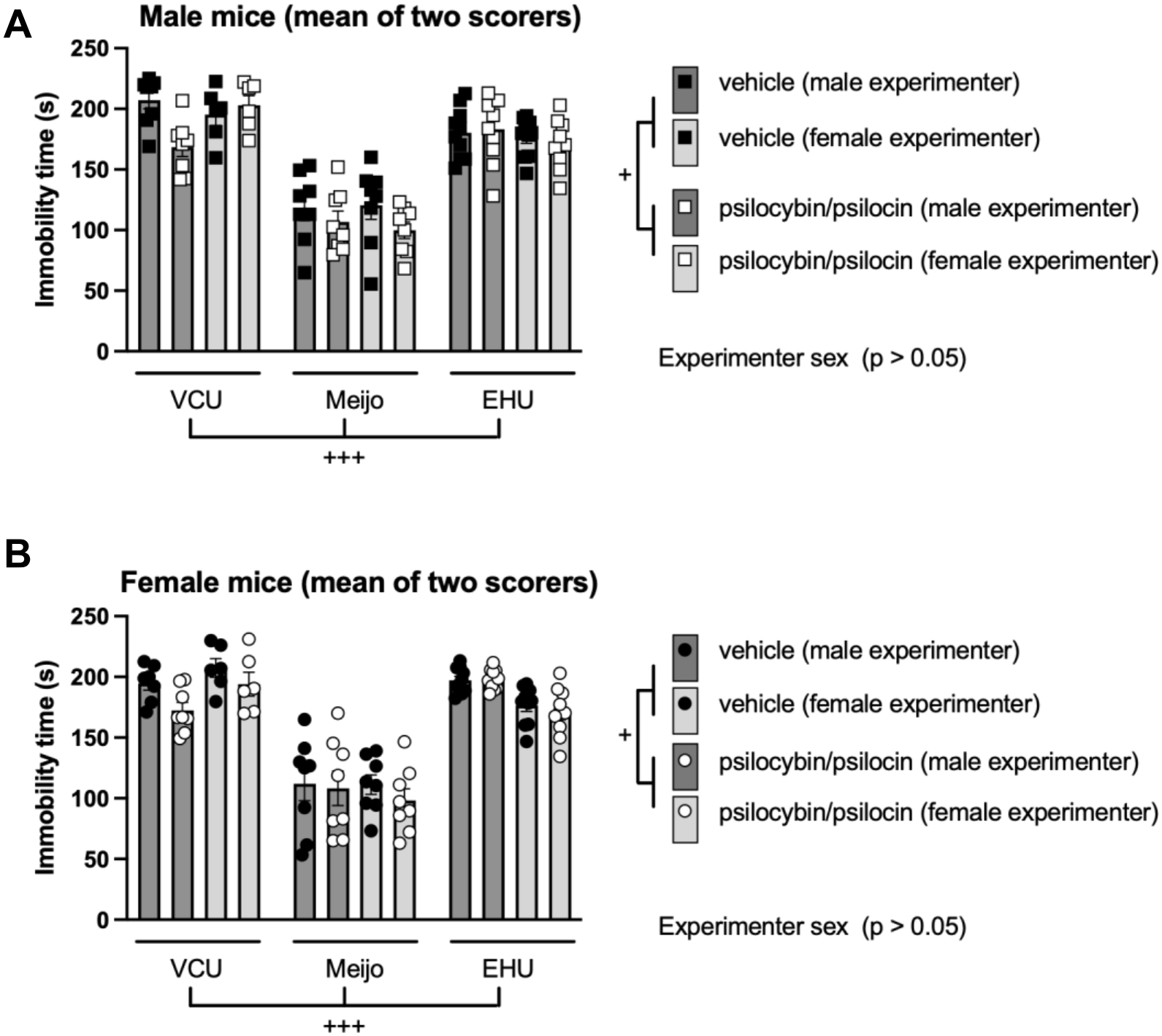
Across-institution FST comparisons using the mean of two scorers. Mice received psilocybin (VCU and EHU), psilocin (Meijo), or vehicle (saline) (1 mg/kg, i.p., for active treatments), and FST immobility was quantified 24 h later. Each recording was independently evaluated by one male and one female scorer blinded to treatment. For each mouse, the mean of the male and female scorers’ immobility measurements was used as a single observation. (**A,B**) Male and female mice tested by male (**A**) or female (**B**) experimenters at VCU, Meijo, and EHU (n = 6-8 mice per sex at VCU, n = 8 mice per sex at Meijo, and n = 10 mice per sex at EHU). Statistical analysis was performed using three-way ANOVA (see Table S1) (^+^p < 0.05, ^++^p < 0.01, ^+++^p < 0.001, n.s., not significant). Data show mean ± S.E.M.

**Supplementary Fig S4.**
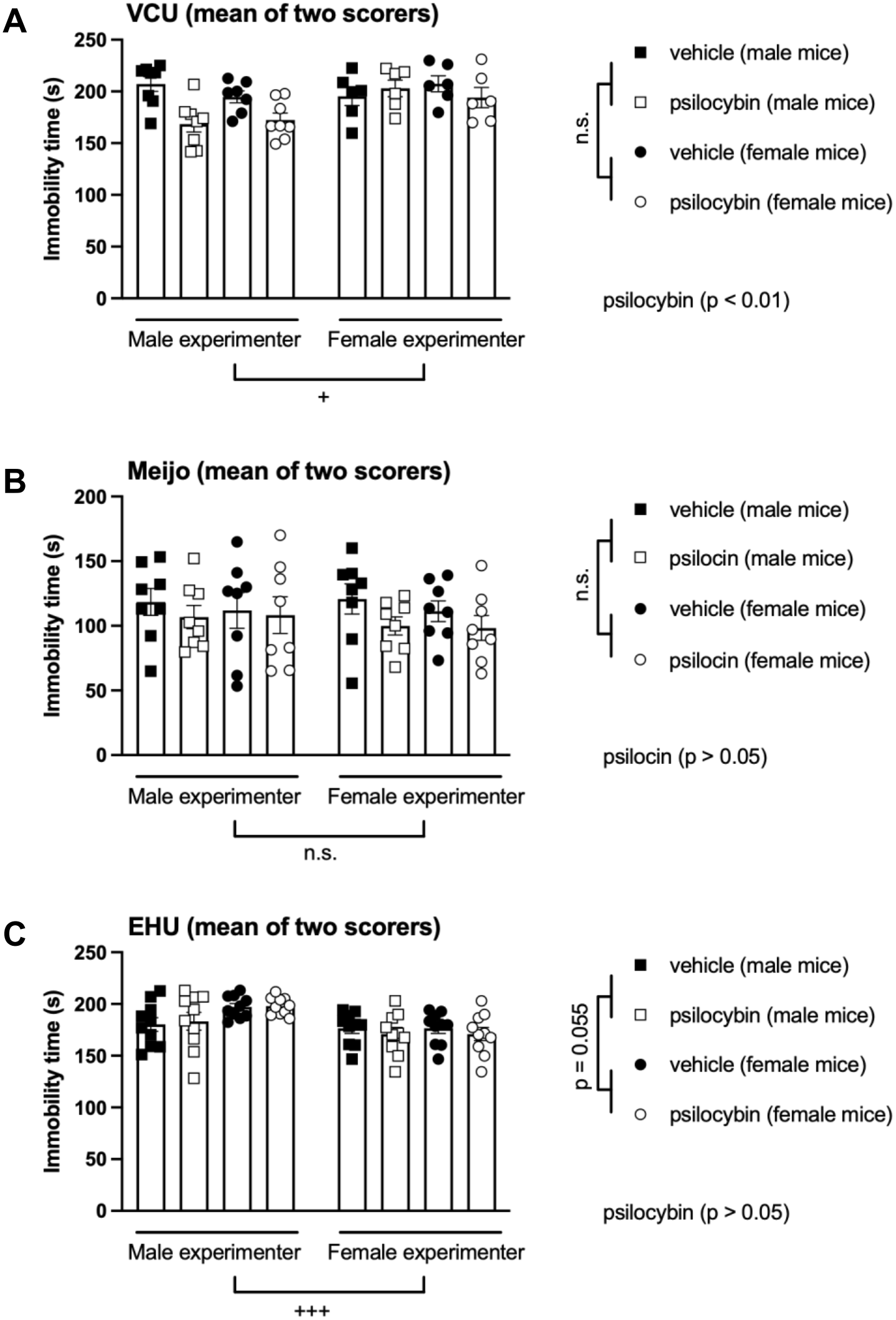
Within-institution FST comparisons using the mean of two scorers. Mice received psilocybin (VCU and EHU), psilocin (Meijo), or vehicle (saline) (1 mg/kg, i.p., for active treatments), and FST immobility was quantified 24 h later. Each recording was independently evaluated by one male and one female scorer blinded to treatment. For each mouse, the mean of the male and female scorers’ immobility measurements was used as a single observation. (**A-C**) Male and female mice at VCU (**A**), Meijo (**B**) and EHU (**C**) (n = 6-8 mice per sex at VCU, n = 8 mice per sex at Meijo, and n = 10 mice per sex at EHU). Statistical analysis was performed using three-way ANOVA (see Table S2) (^+^p < 0.05, ^++^p < 0.01, ^+++^p < 0.001, n.s., not significant). Data show mean ± S.E.M.

**Supplementary Fig S5.**
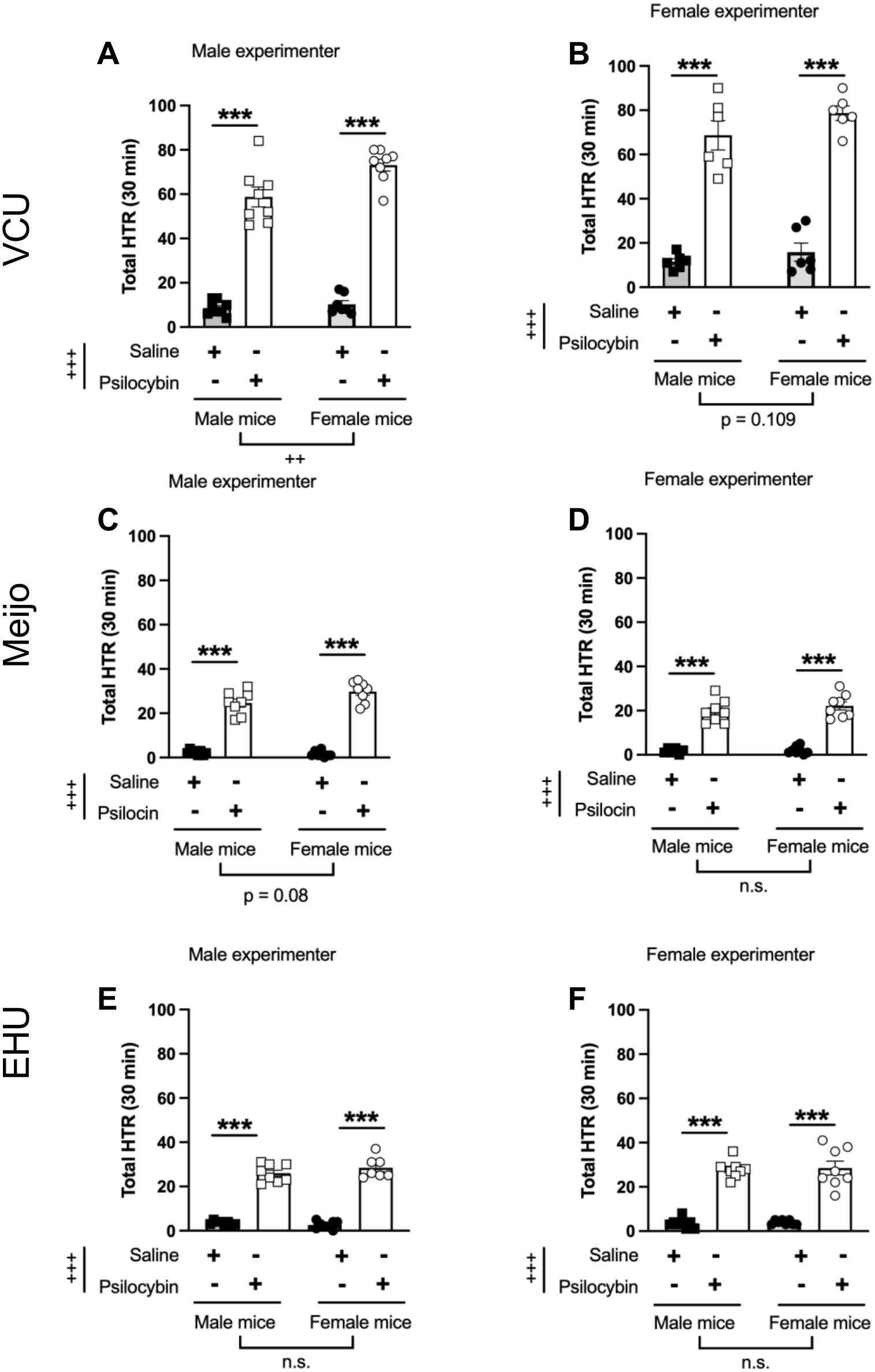
Acute HTR evaluated independently by male and female scorers. Total HTRs were quantified for 30 min immediately after psilocybin (VCU and EHU), psilocin (Meijo), or vehicle (saline) (1 mg/kg, i.p., for active treatments). (**A**) Male and female mice tested by male experimenter at VCU (psilocybin F[1,27] = 385.5, p < 0.001; sex F[1,27] = 7.76, p < 0.01; interaction F[1,27] = 0.488, p < 0.05), (**B**) Male and female mice tested by female experimenter at VCU (psilocybin F[1,20] = 196.5, p < 0.001; sex F[1,20] = 2.80, p = 0.10; interaction F[1,20] = 0.43, p > 0.05), (**C**) Male and female mice tested by male experimenter at Meijo (psilocin F[1,28] = 391.5, p < 0.001; sex F[1,28] = 3.10, p = 0.08; interaction F[1,28] = 5.07, p < 0.05), (**D**) Male and female mice tested by female experimenter at Meijo (psilocin F[1,26] = 169.4, p < 0.001; sex F[1,26] = 1.02, p > 0.05; interaction F[1,26] = 0.61, p > 0.05), (**E**) Male and female mice tested by male experimenter at EHU (psilocybin F[1,27] = 443.9, p < 0.001; sex F[1,27] = 0.53, p > 0.05; interaction F[1,27] = 1.91, p > 0.05), and (**F**) Male and female mice tested by female experimenter at EHU (psilocybin F[1,28] = 192.7, p < 0.001; sex F[1,28] = 0.08, p > 0.05; interaction F[1,28] = 0.005, p > 0.05). Statistical analysis was performed using two-way ANOVA (^+^p < 0.05, ^++^p < 0.01, ^+++^p < 0.001, n.s., not significant) followed by Bonferroni’s multiple comparison test (*p < 0.05, **p < 0.01, ***p < 0.001, n.s., not significant). Data show mean ± S.E.M.

